# Phage-specific serum stability and dose requirements determine efficacy against invasive *Klebsiella pneumoniae* in porcine blood

**DOI:** 10.64898/2026.11.30.770219

**Authors:** Sophia Hanstein, Zhanybek Selpiev, Sebastian Leptihn, Sophie Kähl, Christoph G. Baums, Belinda Loh

**Author notes:** Corresponding author: Dr. Belinda Loh, Fraunhofer Institute for Cell Therapy & Immunology (IZI), Department of Infection Research & Diagnostics, Antimicrobial Biotechnology Unit, Perlickstr. 1, Leipzig, 04103, Germany.

## Abstract

Bacteriophages are promising alternatives to antibiotics for invasive bacterial infections, but their efficacy in blood, and potential immunological effects remain incompletely understood. Here, we investigated the relationship between phage persistence, amplification and bacterial control using two *Klebsiella pneumoniae* phage-host systems in an *ex vivo* porcine blood model. Both phages substantially reduced bacterial burden in blood, but their dose requirements differed markedly. LEJ106 controlled growth of its hypervirulent *K. pneumoniae* host at very low multiplicities of infection and amplified substantially during incubation in infected blood. In contrast, LEJ99 required higher input doses for bacterial growth inhibition and showed a pronounced decline in recoverable titre. In bacteria-free serum, LEJ99 rapidly lost infectivity in native serum but remained stable in heat inactivated or colostrum-deprived serum, implicating heat-sensitive serum-associated factors in its inactivation. LEJ106 remained stable across the tested serum conditions. Efficient phage-mediated bacterial control was not associated with increased levels of the measured inflammatory markers in infected blood. These findings demonstrate substantial differences in the performance of phage-host systems in blood and highlight the importance of assessing phage persistence and amplification under physiologically relevant conditions to guide phage selection and dosing strategies for bloodstream infections.

## Introduction

*Klebsiella pneumoniae* is a leading cause of healthcare-associated infections worldwide, including pneumonia, urinary tract infections and bloodstream infections that can progress to sepsis.^1,2^ The emergence and spread of antimicrobial-resistant strains have made these infections increasingly difficult to treat. At the same time, hypervirulent *K. pneumoniae* (hvKp) strains have emerged that can cause severe invasive disease, including liver abscess and endophthalmitis, in otherwise healthy individuals.^3,4^ Hypervirulence is associated with virulence determinants such as the siderophore aerobactin and regulators of capsule production, including *rmpA*.^4,5^ The acquisition of antimicrobial resistance determinants by hvKp strains further complicates treatment and represents an emerging public health threat.^6^

The ability of *K. pneumoniae* to survive in the bloodstream is an important determinant of invasive disease. Its capsular polysaccharide protects against host immune defences, including complement-mediated killing and phagocytosis, although susceptibility to serum varies between strains.^7–9^ The capsule is also a major determinant of bacteriophage susceptibility, as many *K. pneumoniae* phages recognize capsular polysaccharides as receptors and produce depolymerases that degrade them.^10–14^ By targeting the capsule, phages may not only infect susceptible bacteria but also facilitate their clearance by host immune mechanisms.^15^ Bacteriophages are therefore being investigated as alternatives or adjuncts to antibiotics for infections caused by antimicrobial-resistant *K. pneumoniae*, including invasive infections.^16,17^

*K. pneumoniae* is not restricted to human hosts; it can colonize the intestines of healthy pigs and other livestock and can cause mastitis in sows and septicaemia in piglets.^18–20^ Porcine isolates can also carry virulence determinants associated with hypervirulent *K. pneumoniae*, including the aerobactin locus, which has been identified in isolates from both pigs and humans.^21,22^ The environmental resilience of *K. pneumoniae* and its circulation among humans, animals, and ecosystems reflects the interconnectedness emphasized by the One Health approach.^23,24^

Phage therapy faces several challenges in this setting, including the narrow host range of individual phages, the diversity of *K. pneumoniae* capsule types, and the potential for rapid emergence of phage resistance. An additional challenge is that phage activity under conventional laboratory conditions may not reliably predict performance in the bloodstream, where interactions with serum components can reduce phage infectivity and influence the balance between bacterial proliferation and phage amplification. Consequently, phages capable of infecting a bacterial isolate *in vitro* may differ substantially in their ability to control that isolate in a physiological blood environment. Moreover, phages differ in their stability in serum and their ability to amplify during infection, factors that may critically influence dose requirements and therapeutic outcomes in bloodstream infection. While phage therapy has shown efficacy against *K. pneumoniae* bacteremia in murine models and some *Klebsiella* phages have been reported to retain infectivity in serum, systematic comparisons of host-matched phages in *ex vivo* whole-blood bactericidal assays remain limited.^25–27^

In this study, we used an *ex vivo* porcine blood bactericidal assay to evaluate phage-mediated killing of two invasive *K. pneumoniae* strains: a porcine invasive isolate (strain 17349) and a human hvKp isolate (strain 42KC-108224-1). We isolated and characterized two lytic phages, LEJ99 and LEJ106, each matched to one of these hosts. We then compared their dose requirements for bacterial control, their persistence and amplification in blood, as well as their effects on measured inflammatory markers, observing phage-specific properties. Our findings highlight serum stability and dose requirements as critical determinants of efficacy of phage therapy in blood and provide a framework for selecting and optimizing phages for invasive *K. pneumoniae* infections.

## Materials & Methods

### Bacterial Strains

Two *Kp* strains with different origins and characteristics were investigated in this study. Strain 17349 was originally isolated from a heart valve of a diseased piglet, belongs to ST4741 and is positive for the siderophore gene *iuc*A but negative for the gene encoding the regulator of mucoid phenotype (*rmp*). Strain 42KC-108224-1 is an ST65 strain isolated out of human bile and showing a typical hvKP genotype by being *iuc*A and *rmp*A positive.^28^ Stocks of the strains frozen at -80°C were prepared by supplementing late exponential phase (OD_600_ ∼ 1.5) cultures grown in brain-heart infusion (BHI) broth with glycerol to a final concentration of 15% (v/v).

### Strains and Environmental Samples

*Kp* strains 17349 and 42KC-108224-1 were used as hosts to isolate bacteriophages from sewage water. Sewage water was collected from 3 different sewage treatment plants within the state of Saxony, Germany. Three separate sample pools were created. Each sample pool consisted of 10 different samples collected at the same sewage treatment plant. The sample pools were centrifuged at 3,700 x g for 15 min. After centrifugation, supernatants were filtered through a 0.45 µm PES filter and stored at 4 °C until further use.

### Phage isolation and purification

*Kp* was cultured from a single colony in Lysogeny Broth (LB) and incubated overnight at 37 °C with shaking at 220 RPM. The overnight culture was combined with an environmental sample at a 1:1 (v/v) ratio and incubated for 16 h at 37 °C with agitation (220 RPM). Following incubation, the mixture was centrifuged at 16,000 x g for 10 min. Chloroform was added to the recovered supernatant to a final concentration of 0.05% (v/v), followed by centrifuged at 16,000 x g for 15 min. The resulting aqueous phase was collected and used for downstream phage purification.

Phage purification was performed using the double-agar overlay method and repeated at least 3 times until clonal purity was observed. Briefly, 10-fold serial dilutions of the bacterial-environmental sample were prepared using LB medium. Molten top agar (0.7%) was supplemented with a mid-log phase bacterial culture (OD_600_=0.6, 10% v/v) and phage suspension (1% v/v), mixed and poured onto LB agar plates. After solidification, plates were incubated at 37 °C for 16 h. Individual plaques were selected using a sterile Pasteur pipette and transferred into LB medium, followed by incubation at 4 °C for 16 h. This process was repeated until plaques of uniform morphology were obtained.

### Phage screening

Host range screening was conducted using multiple *Kp* strains grown in liquid LB medium to OD_600_=0.6. Each bacterial culture was mixed with molten 0.7% top agar at 10% (v/v) and overlaid onto pre-prepared LB agar plates. Once the overlays had solidified, phage preparations were spotted onto the agar surface. Plates were incubated at 37 °C for 12 h and subsequently examined for plaque formation.

### Phage titering

Phage titers were determined by preparing ten-fold serial dilutions of purified phage stocks up to 10⁻⁹ in LB medium. Diluted samples were plated using the double-agar overlay method as described above. Plates containing well-separated plaques were selected for enumeration. Phage concentrations were calculated as plaque-forming units per milliliter (PFU/mL) based on plaque counts, dilution factors, and plated volumes.

Efficiency of plating (EOP) assays were performed using the same procedure, substituting alternative Kp strains for the original isolation host.

### *In silico* sequence analyses

Phage genomes were isolated as described in Selpiev *et al.*^14^, and sequenced using Oxford Nanopore Technologies (ONT) long-read and Illumina short-read sequencing. Pre-assembled long-read genome sequences were annotated using Pharokka v1.7.3 against PHROGs, CARD, and VFDB databases.^29^ Genome annotations were further refined using phold v0.1.4 and phynteny v0.1.13 to predict protein functions based on structural homology and gene synteny.^30,31^ Genome termini and packaging mechanisms were predicted using PhageTerm v.1.0.12 against the long-read assemblies.^32^ Genome maps were created using DNAPlotter (Artemis).^33^ Genome-based taxonomic classification was predicted using PHaBOX2.^34^

PHASTEST 3.0 (with default parameters), database version: DB-2020-12-22 was used to identify prophage regions in both host bacterial genomes.^35–37^ Pairwise sequence alignments of PHASTEST-predicted regions against long-read assemblies were conducted using web-based nBLAST.^38^

### Bactericidal assay in porcine blood

The assay was performed as described previously ^28^, with minor modifications. Blood was drawn from 3-week-old Duroc piglets from a conventional German herd.

Blood was inoculated with *K. pneumoniae* strain 17349 at 7.6 × 10^5^ to 8.6 × 10^5^ CFU/mL or strain 42KC-108224-1 at 4.3 × 10^7^ CFU/mL. Immediately after inoculation, an aliquot was serially diluted and plated on Columbia blood agar plates to verify the initial bacterial concentration. Plates were incubated overnight (approximately 17 h) at 37 °C before colony counts were determined. The remaining inoculated blood was incubated for 60 min at 37 °C on a rotator. After 60 min of incubation (t_60min_), the blood was divided into 250 µL aliquots. To each blood aliquot, phage lysate diluted in PBS to a total volume of 10 µL, was added to achieve the desired MOI. The theoretical input phage concentration was calculated from the measured titre of the phage stock, the volume of stock added, and the bacterial concentration measured at t_60min_. The samples were incubated for a further 120 min at 37°C on a rotator (t_180min_). Phage titres in selected plasma samples collected at t_180min_ were determined by the double-agar overlay method. As negative and positive controls, a blood aliquot was treated with PBS and 20 µg/mL of the cephalosporin antibiotic cefquinome (cefquinome sulfate, VETRANAL®, 32472-100MG, Sigma-Aldrich Chemie GmbH, Taufkirchen, Germany), respectively. At time points t_60min_ and t_180min_, samples were diluted to determine CFUs and plasma was collected by centrifugation of the blood samples at 2,000 x g for 15 min at 4 °C, and stored at -80 °C. The survival factor was calculated, which is defined as the CFU at t_180min_ divided to the CFU at t_60min_.

### Statistical analysis

Normal distribution of the data was determined using the Shapiro-Wilk test. Paired samples were analyzed using the Friedman or Wilcoxon test. For grouped data statistical analysis was done using the multiple Wilcoxon test corrected for multiple comparisons using the Holm-Šídák method. Ordinary one-way analysis of variance (ANOVA) with subsequent Tukey’s multiple comparisons test was used to analyze unpaired samples. Means and standard deviations of the results are shown. All statistical analyses were conducted using GraphPad Prism 11.0.2 software.

### Stability of phages in porcine serum

Blood was collected from healthy, 2-week-old piglets (males and females) raised by Landrace sows on a conventional farm into serum collection tubes. Samples were centrifuged at 2,090 x g for 15 min at room temperature, and the recovered serum was stored at -80°C until use. Serum samples were analysed individually without pooling. Of the 12 conventional serum samples, six were obtained from freshly collected blood and stored for approximately 20 h before use, whereas six were obtained from a serum bank and had been stored for approximately 1.5 years. Colostrum-deprived serum (CDS) was collected from neonatal piglets born dead or moribund to sows with a 50:50 Large White-Landrace F1 genetic background, on a conventional farm. Serum was collected immediately after farrowing or death and stored at -80°C until use. Serum samples were analysed individually without pooling, with each data point representing serum from a different piglet. Native and heat-inactivated conditions were generated from paired aliquots of the same serum or CDS sample.

Frozen serum and CDS samples were thawed before use. For heat inactivation, aliquots were incubated at 56 °C for 30 min and subsequently cooled at room temperature for 30 min. For each animal, the serum or CDS sample was divided into paired aliquots for the native and heat-inactivated conditions; the native aliquot underwent the same handling apart from the heat-treatment step.

Phage lysates were adjusted to the concentration used in the bactericidal assay with *K. pneumoniae* strain 17349 and added to native or heat-inactivated serum and CDS. Samples were incubated for 2 h at 37 °C with rotation. Aliquots were collected immediately before and after incubation and stored at -80 °C until phage titering. Infective phage titers were determined using the double-agar overlay method described above. Statistical analysis was performed using Multiple Wilcoxon test as described under Statistical analysis.

### Declaration for use of AI tools

Following preparation of the initial manuscript draft by the authors, Perplexity (Perplexity AI) and ChatGPT (OpenAI) were used to assist with language editing. Subsequent manuscript versions were written and revised by the authors. An initial version of the schematic illustration in Figure 6 was generated using Perplexity, based on author-provided concepts and instructions, and subsequently modified by the authors using Adobe Illustrator 2026 (version 30.0). The authors reviewed all AI-assisted content and take full responsibility for the accuracy and integrity of the final manuscript and figures.

## Results

### Identification and characterization of distinct phages infecting porcine and human *K. pneumoniae* isolates

Two lytic phages, LEJ99 and LEJ106, were isolated from sewage using two invasive *K. pneumoniae* strains as hosts: LEJ99 was isolated on strain 17349, an invasive porcine isolate, whereas LEJ106 was isolated on strain 42KC-108224-1, a human hypervirulent *K. pneumoniae* (hvKp) isolate.^28^ Both phages formed clear plaques on their respective isolation hosts but differed in plaque morphology and virion structure (Figure 1). LEJ99 produced small, clear plaques surrounded by a very thin, faint halo, whereas LEJ106 formed larger, well-defined plaques with two concentric halo rings of differing transparency (Figure 1). Transmission electron microscopy (TEM) revealed distinct virion morphologies: LEJ99 exhibited a siphovirus-like morphology, with a long, non-contractile tail, whereas LEJ106 displayed a myovirus-like morphology with a contractile tail.

**Figure 1:**
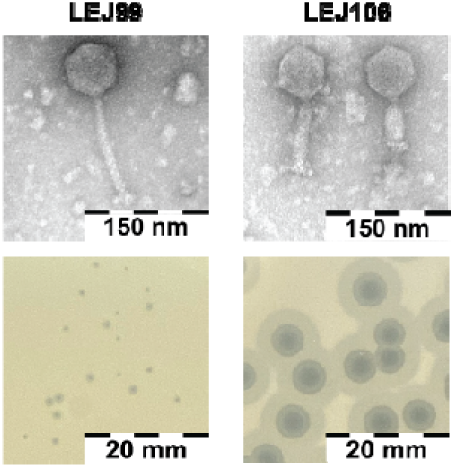
Morphology and plaque phenotype of LEJ99 and LEJ106. Representative transmission electron microscopy (TEM) images of purified LEJ99 and LEJ106 virions (upper panels) and representative plaque morphology on their respective bacterial hosts (lower panels). LEJ99 and LEJ106 display distinct virion morphologies and produce clearly different plaque phenotypes. Scale bars are 100 nm for TEM images and 20 mm for plaque images.

The host ranges of LEJ99 and LEJ106 were subsequently assessed against a panel of 45 *K. pneumoniae* strains. Sequence types, predicted K- and O-antigen types, antibiotic resistance profiles and the presence of the *rmp* operon were characterized using whole genome sequence data for our strain collection (Supplementary Table S1). LEJ99 displayed a narrow host range, forming plaques only on its original isolation host, strain 17349. In contrast, LEJ106 infected five strains of 45 tested isolates, including its original host, 42KC-108224-1. The four additional susceptible strains included two K2 isolates, matching the capsule type of the isolation host, and isolates of the K3 and K64 capsule types (highlighted in Supplementary Table). All susceptible strains except the K64 isolate shared the O1ab O-antigen type. Neither phage infected the other phage’s original host: LEJ99 did not infect strain 42KC-108224-1, and LEJ106 did not infect strain 17349.

Genome sequencing revealed that LEJ99 possesses a 55,685 bp double-stranded DNA genome containing 78 predicted open reading frames (ORFs), whereas LEJ106 has a 48,371 bp genome containing 86 predicted ORFs (Figure 2). Of these, 39 ORFs in LEJ99 (50.0%) and 41 in LEJ106 (47.7%) were annotated as hypothetical proteins. The remaining predicted genes were assigned putative functions associated with virion morphogenesis and DNA packaging, tail assembly, DNA replication and metabolism, and host-cell lysis, and other functions. Both genomes displayed a modular genomic organization characteristic of tailed bacteriophages. Genome-based taxonomic classification assigned LEJ99 and LEJ106 to the genera *Yonseivirus* and *Geezettvirus*^39^, respectively. PhageTerm analysis predicted a headful DNA-packaging mechanism for both phages, and their genomes are therefore presented as circular maps (Figure 2).

**Figure 2:**
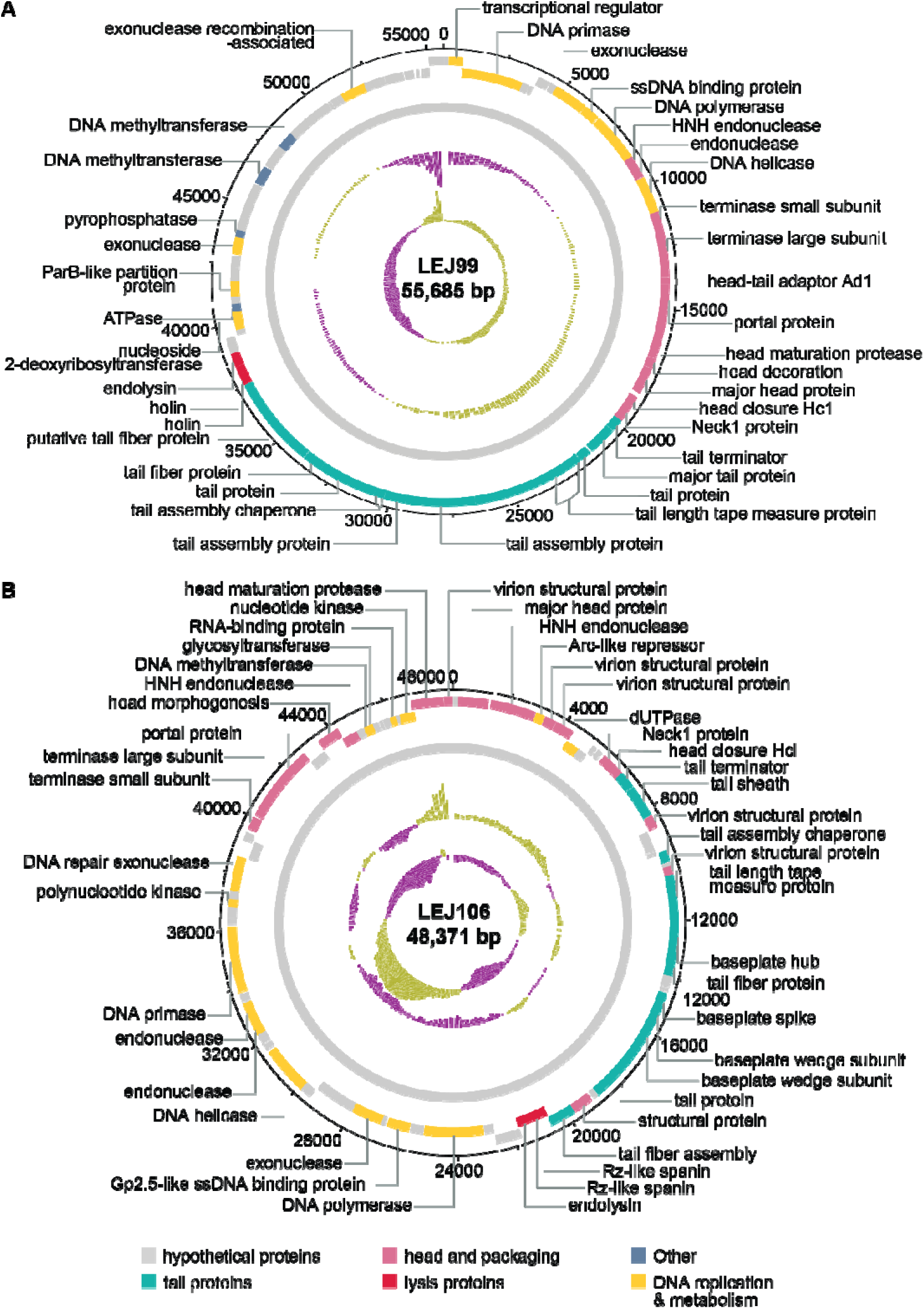
Genome organisation of bacteriophages LEJ99 and LEJ106. Circular genome maps of (A) LEJ99 (55,685 bp) and (B) LEJ106 (48,371 bp). Predicted coding sequences are coloured according to functional annotation: hypothetical proteins (grey), tail proteins (teal), head and DNA-packaging proteins (pink), lysis-associated proteins (red), DNA replication and metabolism proteins (yellow), and proteins assigned other functions (blue). The inner tracks show GC content (%) and GC skew. Circular maps represent genome organisation and do not imply that the packaged genomes are physically circular.

Genome annotation did not identify recognizable genes associated with lysogeny in either phage, supporting a predicted lytic lifestyle. Furthermore, neither phage genome was detected in the genome of its respective isolation host. PHASTEST identified three predicted intact prophages in strain 17349, but pairwise sequence alignments revealed no detectable similarity between these regions and LEJ99. No prophage regions were predicted in strain 42KC-108224-1. These findings are consistent with both phages having a lytic lifestyle.

The genome analysis also identified a putative depolymerase gene in LEJ106 (ORF 30), whereas no corresponding gene was identified in LEJ99. To investigate whether this genomic difference was associated with a difference in biofilm activity, both phages were assessed against mature biofilms of their respective hosts (Supplementary Figure S1). LEJ106 significantly reduced both biofilm mass and metabolic activity across the tested dose range, whereas LEJ99 did not significantly affect either parameter under the conditions tested.

### Host-matched phages suppress invasive *K. pneumoniae* in porcine blood

To assess phage-mediated bacterial control in a physiologically relevant setting for bloodstream infections, we evaluated LEJ99 and LEJ106 against their respective hosts using an *ex vivo* porcine whole-blood bactericidal assay. Heparinized blood from 3-week-old piglets was inoculated with *K. pneumoniae* 17349 or hvKp 42KC-108224-1 and incubated for 60 min to allow bacterial proliferation. Phages were then added at defined multiplicities of infection (MOIs) and bacterial survival was assessed after a further 120 min. The survival factor was calculated as the ratio of bacterial CFU at 180 min to that at 60 min, with a value of 1 indicating no net change in viable bacterial counts during the treatment period.

LEJ99 reduced the survival of its host, strain 17349, in porcine blood, but its activity was strongly dependent on the MOI (Figure 3). In an initial experiment, LEJ99 at an MOI of 2000:1 (phage:bacteria) significantly reduced the survival factor compared with untreated infected blood, with a reduction similar in magnitude to that observed with the antibiotic cefquinome (20 µg/mL). By contrast, LEJ106, tested against strain 17349 at an MOI of 400, did not suppress bacterial growth (Figure 3, left panel). In a subsequent dose-response experiment, LEJ99 significantly reduced bacterial survival at an MOI of 30, whereas net bacterial proliferation was observed at MOIs of 3 and below (Figure 3, centre panel). These findings indicate that LEJ99 can kill its host in porcine blood, but requires a high phage-to-bacterium ratio under the conditions tested.

**Figure 3:**
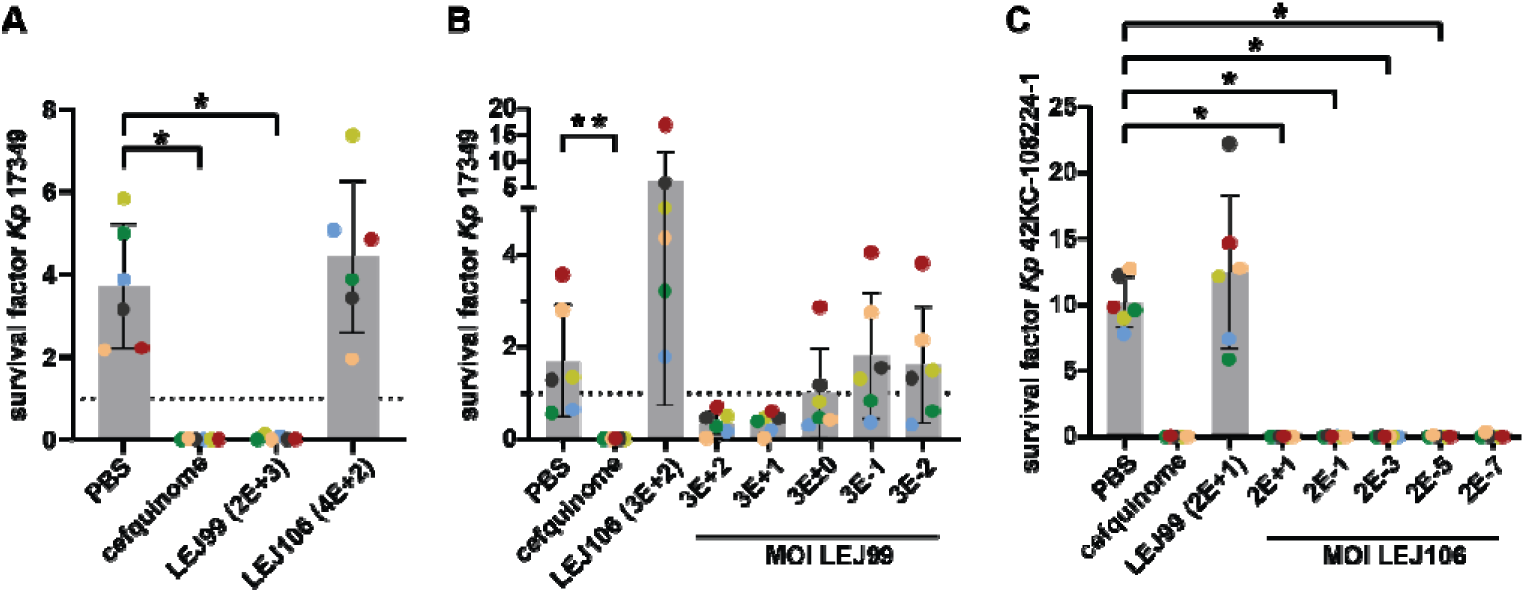
Activity of LEJ99 and LEJ106 against *K. pneumoniae* in porcine blood. Survival of *K. pneumoniae* strain 17349 (A & B) and hvKp strain 42KC-108224-1 (C) following treatment with the indicated phages and multiplicities of infection (MOIs). PBS served as the untreated control, and cefquinome (20 µg/mL) was included as an antibiotic control. **A:** Survival of strain 17349 following treatment with cefquinome, LEJ99 (MOI 2000), or LEJ106 (MOI 400). **B:** Survival of strain 17349 following treatment with LEJ106 (MOI 300) or LEJ99 at MOIs of 300, 30, 3, 0.3, and 0.03. **C:** Survival of strain 42KC-108224-1 following treatment with cefquinome, LEJ99 (MOI 20) or LEJ106 at the indicated MOIs. The survival factor was calculated as the ratio of bacterial CFU at 180 min to CFU at 60 min. Each point represents an individual biological replicate; bars indicate the mean and error bars indicate [SD/SEM]. The dotted horizontal line indicates a survival factor of 1, corresponding to no net change in viable bacterial counts between 60 and 180 min. Statistical significance was assessed using Wilcoxon test (left panel) and Friedman test (center and right panels). Asterisks (*) indicate statistical significance (* *P* < 0.05; ** *P* < 0.01).

We next assessed LEJ106 against its host, hvKp strain 42KC-108224-1. In contrast to the activity of LEJ99 against strain 17349, LEJ106 efficiently suppressed bacterial proliferation across the entire MOI range tested, including at MOIs far below 1 (Figure 3, right panel). Even at the lowest MOI tested, the survival factor remained below 1, indicating a net reduction in viable bacterial counts relative to the start of the treatment period. LEJ99, by comparison, required an MOI of at least 30 to suppress strain 17349 under the conditions tested. Together, these experiments demonstrate that both phages can mediate killing of their host strains in porcine blood, but their apparent dose requirements differ markedly.

### Serum-associated loss of LEJ99 infectivity coincides with its high dose requirement in porcine blood

To investigate whether differences in phage persistence could contribute to the contrasting dose requirements observed in the bactericidal assays, we quantified infective phage titres in plasma collected at the end of the 2 h incubation in *K. pneumoniae*-infected porcine blood. For LEJ99, the recovered titre decreased with decreasing input MOI and, for most samples, fell below the theoretical titre added at the start of treatment. This indicates a net loss of recoverable infective LEJ99 particles during incubation in infected blood.

In stark contrast, LEJ106 titres increased substantially during incubation in blood infected with its matched host, hvKp strain 42KC-108224-1. At an MOI of 0.00002, the recovered LEJ106 titre rose from the theoretical 1.2 × 10^3^ PFU/mL at the time of addition to 9.6 × 10^10^ ± 1.5 × 10^10^ PFU/mL after 2 h (mean ± SD; Figure 4D), demonstrating efficient replication. Across the MOI range tested, recovered LEJ106 titres in plasma consistently exceeded the corresponding input titres.

**Figure 4.**
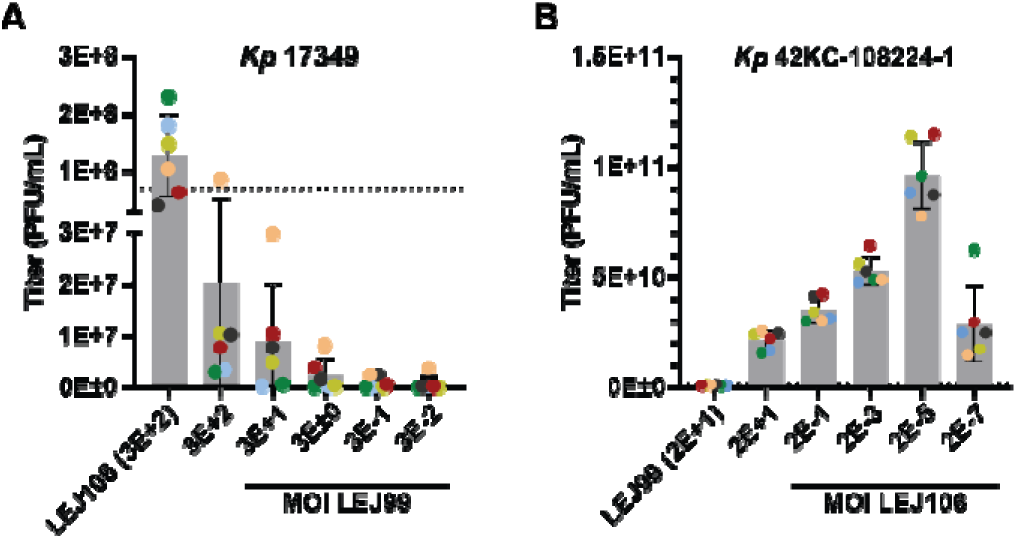
Differential persistence and amplification of LEJ99 and LEJ106 in porcine blood. Infective phage titres recovered from plasma at the end of the 2 h bactericidal assay following treatment of *K. pneumoniae*-infected porcine blood with the indicated input MOIs. **A:** Infective titres recovered following treatment with LEJ106 at an MOI of 300 or LEJ99 at MOIs of 300, 30, 3, 0.3, and 0.03. **B:** Infective titres recovered following treatment with LEJ99 at an MOI of 20 or LEJ106 at MOIs of 20, 0.2, 0.002, 0.00002, and 0.0000002. Bars show mean PFU/mL and coloured points represent individual biological replicates; error bars indicate SD. Dotted horizontal lines indicate the theoretical phage titre present immediately after phage addition for the highest MOIs (300 for Kp17349 and 20 for Kp42KC-108224-1), which is 7 × 10^7^ PFU/mL for Kp17349 and 1.2 × 10^9^ PFU/mL, calculated from the input phage concentration and bacterial density.

These findings provide insight into the distinct dose-response profiles observed in the bactericidal assays. The substantial increase in LEJ106 titre during incubation in porcine blood containing its matched host is consistent with productive phage amplification and may explain why LEJ106 suppressed bacterial proliferation even at very low initial MOIs. In contrast, the decrease in recoverable LEJ99 titre suggests a loss of infectivity during incubation in porcine blood. This may have reduced the number of infectious particles available for infection, contributing to the higher initial MOIs required for LEJ99 to suppress bacterial proliferation.

### Loss of LEJ99 infectivity in serum may contribute to its higher dose requirement in porcine blood

Given the contrasting phage titre patterns observed in porcine blood, we next examined the effects of different serum preparations on the infectivity of both phages. LEJ99 and LEJ106 were incubated in bacteria-free native or heat-inactivated porcine serum from conventionally reared piglets, or in native or heat-inactivated colostrum-depleted serum (CDS). Infective phage numbers were determined immediately after phage addition and after 2 hours of incubation. LEJ99 showed a significant decrease in titre in native serum, whereas no significant titre change was detected in heat-inactivated serum or either CDS preparation (Figure 5). This pattern suggests that heat-sensitive components of native serum may contribute to the loss of recoverable LEJ99 infectivity, although the responsible components and mechanisms remain unknown. In contrast, LEJ106 titres did not change significantly under any of the tested conditions, including native serum. Thus, LEJ99 and LEJ106 showed distinct patterns of infectivity persistence in porcine serum. The loss of recoverable LEJ99 infectivity in native serum may explain the higher input doses required to suppress its matched host in blood, whereas the persistence of LEJ106 infectivity in serum is consistent with its ability to reach high titres during incubation in infected blood, where productive amplification may occur.

**Figure 5.**
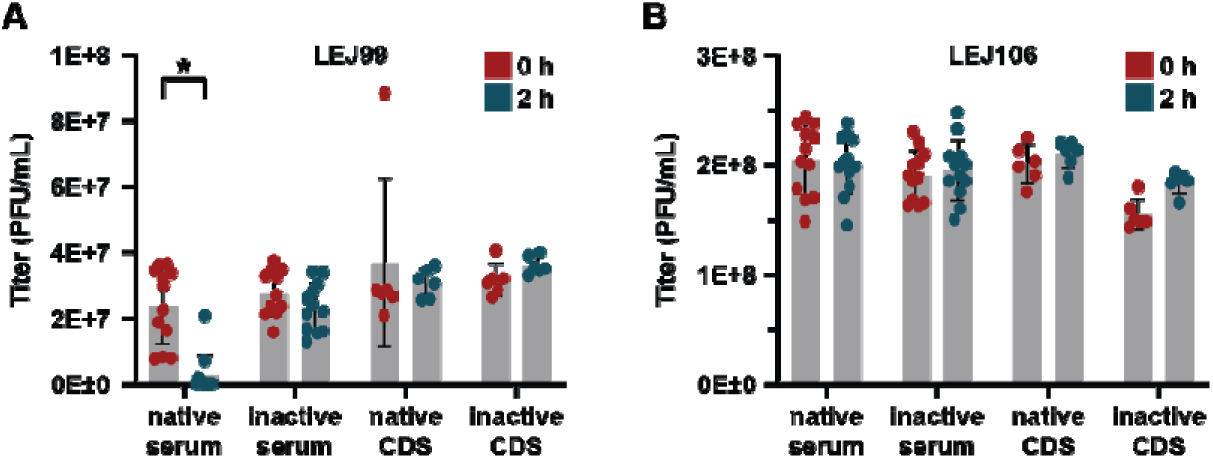
Persistence of LEJ99 and LEJ106 infectivity in porcine serum. Infective phage titres following incubation of LEJ99 and LEJ106 in bacteria-free porcine serum for 2 h at 37°C. Phages were incubated in native or heat-inactivated serum from conventionally reared piglets, or in native or heat-inactivated colostrum-depleted serum (CDS). Serum samples from individual piglets were tested separately. Coloured points represent individual piglets, while bars indicate the group mean. Infective phage titres were determined immediately after phage addition (t₀) and after 2 h of incubation (t₂_h_). Error bars indicate standard deviation (SD). Statistical significance was determined using multiple Wilcoxon test; * *P* < 0.05.

**Figure 6.**
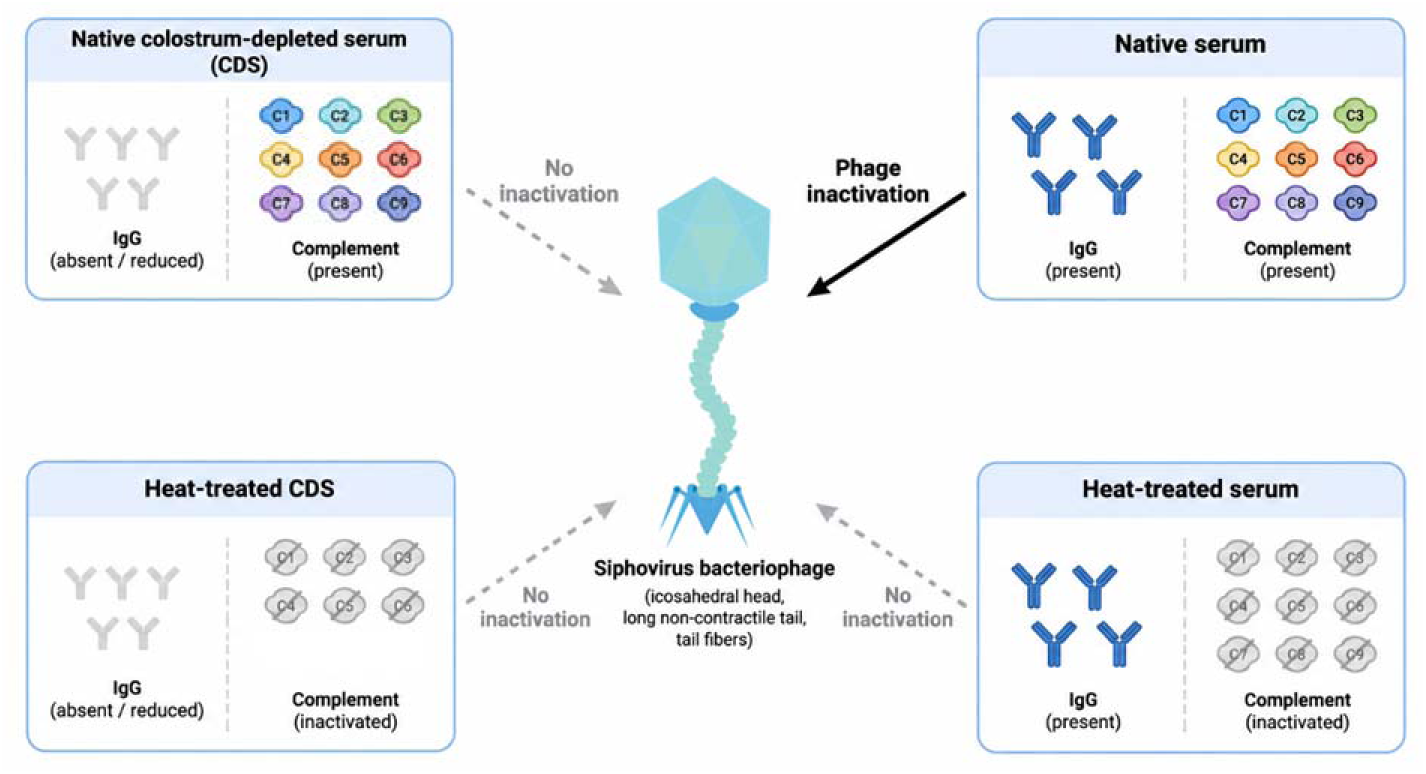
Proposed model of LEJ99 inactivation by porcine serum. Schematic representation of the proposed roles of immunoglobulin G (IgG) and complement in LEJ99 inactivation in native serum, native colostrum-depleted serum (CDS), heat-treated serum, and heat-treated CDS. Active and heat-inactivated complement are indicated by coloured and grey symbols, respectively. The schematic was initially generated using Perplexity (Perplexity AI) and subsequently modified by the authors using Adobe Illustrator 2026 (version 30.0).

## Discussion

*Ex vivo* whole-blood assays provide suitable systems to evaluate phage-mediated bacterial control in the presence of circulating host cells and soluble serum factors. Porcine blood offers a translationally informative experimental system, given the similarities between pigs and humans in several aspects of innate immunity and peripheral-blood leukocyte composition.^40^ To our knowledge, this is the first study to apply an *ex vivo* porcine whole-blood infection model to compare phage dose requirements for bacterial control alongside changes in recoverable phage titres. Using two matched *K. pneumoniae* phage-host systems, we found markedly different dose requirements were associated with contrasting serum stability and amplification profiles.

LEJ106 efficiently suppressed growth of its hvKp host at very low MOIs and achieved high post-incubation titres in plasma, whereas LEJ99 required high initial doses and showed reduced recoverable infective titres during incubation in infected blood. Efficient phage-mediated bacterial control was not associated with increased levels of the measured inflammatory markers in infected porcine blood. The contrasting behaviour of these two phage-host systems demonstrates that phage performance in blood cannot be inferred from host susceptibility alone. Instead, extracellular persistence and the capacity for amplification during infection may substantially influence the dose required to control bacterial proliferation. These findings support incorporating physiological blood-based assays into phage selection when developing dosing strategies for invasive *K. pneumoniae* infections.

The markedly different dose requirements of LEJ99 and LEJ106 in porcine blood were accompanied by distinct phage-only stability profiles in serum. In the absence of bacteria, LEJ99 lost infectivity after two hours incubation in native porcine serum, whereas no significant decline was observed in heat-inactivated serum, colostrum-depleted serum (CDS), or heat-inactivated CDS. In contrast, LEJ106 remained stable in all tested serum preparations. The loss of LEJ99 infectivity in native serum, but not after heat inactivation, indicates that one or more heat-sensitive serum-associated factors contribute to phage inactivation under the tested conditions. The absence of LEJ99 loss in colostrum-depleted serum further suggests that serum factors associated with colostrum exposure may contribute to this activity; however, the responsible factor cannot be identified from the present experiments. In infected blood, LEJ99 likewise showed reduced recoverable titres, whereas LEJ106 achieved high post-incubation titres at low input MOIs in the presence of its matched hvKp host. The latter finding is consistent with productive amplification of LEJ106 during infection. Together, these complementary experiments link differences in extracellular phage persistence and phage population dynamics during infection with contrasting dose requirements for bacterial control. Although they do not establish a direct causal relationship, the findings suggest that both properties should be considered when evaluating phages for bloodstream applications.

The serum experiments provide further clues to the factors underlying the loss of LEJ99 infectivity. Overall, LEJ99 was inactivated in native serum but remained stable in both native and heat-inactivated colostrum-depleted serum (CDS). Serum samples from individual piglets were tested separately, and the measurements were summarized as group means. Inter-individual variability was evident, particularly in native CDS, where a single high baseline titre contributed substantially to the standard deviation. Biological differences between piglets may contribute to the observed variability. The overall pattern suggests that LEJ99 inactivation may involve an interaction between a colostrum-derived component, potentially maternal immunoglobulins such as IgG, and a heat-labile serum factor. The abolition of inactivation following heat treatment implicates complement or other heat-sensitive serum proteins as potential mediators. However, the absence of phage inactivation in CDS could be explained by differences in complement activity, the absence of colostrum-derived components, or both. Targeted immunoglobulin and complement depletion and reconstitution experiments, together with direct assessment of complement activity under the assay conditions and phage-binding experiments, are required to confirm whether these components act in concert to mediate LEJ99 inactivation. Recently, inactivating antibodies against an administered phage was reported to cause therapeutic failure in a human patient.^41^ An anti-LEJ99 antibody or antibodies are a possible explanation for the selective loss of the phage infectivity. Cross-reactive antibodies could originate from maternal exposure to circulating phages, including particles released from induced prophages, and be transferred to piglets through colostrum.

Several phage and host factors may explain the differences in bacterial killing and inactivation. LEJ99 and LEJ106 differ in morphology, genome size and gene content, and host range, which could influence interactions with serum constituents, access to the bacterial surface, adsorption, and productive replication in blood. The two host strains also differ in their predicted capsule types, K63 for the LEJ99 host and K2 for the LEJ106 host, while both are predicted to carry O1ab O antigen. Capsule properties can influence bacterial interactions with innate immune defence mechanisms and the accessibility of the bacterial surface to phages. In addition, the predicted depolymerase-associated gene in LEJ106 raises the possibility that capsule degradation contributes to its interaction with its host. The plaque halos, together with the predicted depolymerase-associated gene, support a capsule-depolymerizing activity, which may facilitate phage access to encapsulated *K. pneumoniae* cells and increase bacterial susceptibility to complement-mediated killing by exposing bacterial surface structures otherwise shielded by the capsule. However, plaque or phage morphology, and genome annotation alone cannot establish the molecular basis of the serum phenotype or fully explain the distinct activities observed in blood. Further work is needed to establish whether these genomic and phenotypic differences contribute directly to the contrasting behaviour of the two phage-host systems.

A key concern in phage therapy for bloodstream infection is the potential for exacerbated inflammation due to rapid bacterial lysis and endotoxin release. When interpreting cytokine responses in our experimental system, bacterial components present in the laboratory phage preparation, including residual LPS from the propagation host, could contribute to the measured response. In our system, efficient killing of hvKp by LEJ106 at low MOIs was not associated with higher TNF-α or IL-1β concentrations compared with cefquinome-treated controls (Supplementary data). TNF-α increased over the 2 h incubation period in infected blood, but phage treatment did not augment this increase relative to cefquinome-treated controls. These findings are consistent with murine bacteremia studies in which phage treatment reduced bacterial loads in blood and tissues without overt signs of heightened systemic inflammation.^42^ Nevertheless, the cytokine analysis was limited to two analytes; the absence of differences in these two markers does not exclude effects on other components of the inflammatory response. Broader immune profiling, including additional cytokines, chemokines, and markers of endothelial activation, will be needed to fully exclude subtle immunomodulatory effects of phage treatment in blood.

To our knowledge, this is the first systematic demonstration that phage-specific persistence and amplification dynamics in an *ex vivo* blood environment can be associated with profoundly different dose requirements for bacterial control. Previous studies have established that mammalian blood and serum can substantially modify bacteriophage activity but have generally addressed individual aspects of this interaction rather than integrating extracellular phage stability, bacterial killing, and phage population dynamics. For example, Ma et al. (2018) demonstrated that phage-mediated killing of extraintestinal pathogenic *Escherichia coli* in human blood was strongly influenced by the blood environment and could be enhanced by supplementation with divalent metals, identifying host-mediated inhibition as an important determinant of efficacy.^43^ However, that study did not compare phages with markedly different serum persistence or relate phage amplification in blood to differences in the dose required for bacterial suppression. Similarly, Hesse et al. (2021) investigated bacteriophage activity against multidrug-resistant *K. pneumoniae* in murine and human biological fluids and showed that serum-associated factors can interfere with phage efficacy, but did not systematically examine contrasting phage-specific amplification kinetics in an *ex vivo* whole-blood model.^25^ These findings support the general principle that phage performance in physiological fluids cannot be inferred reliably from conventional *in vitro* susceptibility assays, while leaving unresolved how differences in phage persistence and replication translate into quantitative differences in therapeutic dose requirements.

Evidence from other bacterial species further indicates that the relevant mechanisms may be phage- and host-specific. In *Staphylococcus aureus*, Petrovic Fabijan et al. (2020) monitored bacterial and phage kinetics during intravenous phage therapy and concluded that the observed blood kinetics supported repeated high-dose administration, although the study was clinical and did not experimentally dissect the contribution of serum stability to phage efficacy.^44^ More recently, Campobasso *et. al.* (2025) showed that human serum lipids can impair phage infectivity against *S. aureus* in a strain-dependent manner, demonstrating that serum-mediated inhibition may arise through mechanisms other than direct phage neutralisation.^45^ In *P. aeruginosa*, Abd El-Aziz et al. (2019) reported that phage treatment enhanced complement-mediated bacterial lysis and clearance in a mouse lung infection model, illustrating that phages may interact synergistically with host antibacterial mechanisms rather than simply acting as autonomous bactericidal agents.^46^ Collectively, these studies show that blood and serum can either inhibit or modify phage activity across diverse bacterial pathogens. In contrast, the present study directly links phage-specific loss of infectivity or amplification in a blood environment with large differences in the MOI required for bacterial control. The distinguishing feature is therefore not the observation that serum affects phages *per se*, but the integration of physiological phage persistence, replication dynamics, and quantitative dose–response relationships within the same *ex vivo* blood model.

Several limitations should be considered when interpreting these findings. First, the *ex vivo* porcine blood model, while translationally relevant, does not capture the full complexity of an *in vivo* infection, including immune cell trafficking, organ-specific pharmacokinetics, and clearance mechanisms. Phage pharmacokinetics *in vivo* may differ substantially from the short temporal window examined here, and tissue distribution, renal clearance, and reticuloendothelial uptake could influence effective concentrations at infection sites.

Despite these limitations, our results have several translational implications. First, they support the use of *ex vivo* blood assays as an early screening tool to identify phages with favorable stability and amplification profiles in blood, complementing traditional host-range and genomic characterization. Phages that maintain or increase infectivity in blood may require lower doses to achieve therapeutic concentrations, potentially reducing manufacturing and delivery burdens. Second, the data underscores the importance of considering phage-specific serum stability when designing dosing regimens for invasive infections; phages prone to serum inactivation may need higher initial doses, or more frequent administration. Finally, the lack of increased inflammatory markers in this system is reassuring but should be confirmed in more comprehensive immunological assays and *in vivo* models before drawing strong safety conclusions.

Future work should focus on expanding the panel of phages and hosts to determine how generalizable these findings are across *K. pneumoniae* lineages, capsule types, and virulence profiles. Integrating phage genomics with functional readouts in blood and biofilm assays may enable predictive models of phage performance in invasive infection contexts. In parallel, *in vivo* studies in relevant animal models will be essential to validate the pharmacokinetic and pharmacodynamic principles suggested by this *ex vivo* system and to optimize dosing strategies for clinical translation.

## Acknowledgements

We thank Dr. Mathias Müsken for carrying out transmission electron microscopy. We acknowledge the support of Hanna Rubenbauer in the biofilm assays.

## Data availability

Annotated bacterial strain and phage genome assemblies, along with the corresponding raw reads were submitted to European Nucleotide Archive (ENA) under the following project accession: PRJEB127358.

## Author Contributions: (according to CRediT)

**Sophia Hanstein**: Data curation, Formal analysis, Investigation, Methodology, Validation, Writing – review & editing; **Zhanybek Selpiev**: Data curation, Formal analysis, Investigation, Methodology, Validation, Writing – review & editing; **Sebastian Leptihn**: Conceptualization, Validation, Visualization, Writing – original draft, Writing – review & editing; **Sophie Kähl**: Data curation, Formal analysis, Supervision, review; **Christoph G. Baums**: Conceptualization, Resources, Project administration, Supervision; Writing – review & editing; **Belinda Loh**: Conceptualization, Resources, Project administration, Supervision, Validation, Visualization, Writing – original draft, Writing – review & editing.

## Ethics approval and consent to participate

All collection of porcine blood was conducted by veterinarians and in accordance with the principles outlined in the European Convention for the Protection of Vertebrate Animals Used for Experimental and other Scientific Purposes and the German Animal Protection Law (Tierschutzgesetz). Collection of blood was approved by the “Landesdirektion Sachsen” (permit number TV vG 01/23), which includes review through the registered ethics committee of this institution.

