## Supplementary Material for "Phage-specific serum stability and dose requirements determine efficacy against invasive *Klebsiella pneumoniae* in porcine blood"

### Supplemental Data

#### Activity of phages against mature *K. pneumoniae* biofilms

##### Materials and Methods:

**Determination of phage effects on Kp biofilms.** The antibiofilm effect of phage LEJ99 and LEJ106 on 24 h-old biofilms of *K. pneumoniae* 17349 and 42KC-108224-1, respectively, was determined using the crystal violet assay and the resazurin assay. A standardized bacterial suspension with a concentration of $1 \times 10^6$ CFU/mL in LB broth was incubated for 24 h at 37 °C in a 96-well plate (200 µL per well). Wells with LB broth only were included as a blank. After incubation, the wells were washed gently three times with sterile PBS before adding the phage lysate at different concentrations in PBS with 200 µL per well in triplicate. Blank wells and wells indicating the untreated biofilm mass were filled with sterile PBS. The plates were incubated for 24 h at 37 °C again. After incubation, either the crystal violet or the resazurin assay was conducted as described previously (Hanstein et al., 2025), except that all reagent volumes were doubled due to the doubled initial volume of bacterial suspension and resazurin assay incubation time was 5 h.

Each experiment was conducted three times. Statistical analysis was done using one-way ANOVA.

##### Results

Biofilm-associated *K. pneumoniae* infection is not in any case equivalent to an infection of the bloodstream; however, biofilms on intravascular catheters and other indwelling medical devices can act as persistent reservoirs that seed bacteremia or recurrent sepsis. We therefore assessed phage activity against mature biofilms as a complementary context-specific phenotype. LEJ99 did not significantly reduce the mass or metabolic activity of mature 17349 biofilms across the tested dose range ($1 \times 10^6$ to $1 \times 10^8$ PFU/well; Suppl Fig S1 A and B). In contrast, LEJ106 significantly decreased both biofilm mass and metabolic activity of its matched hvKp host, 42KC-108224-1, at all tested doses ($2.5 \times 10^5$ to $2.5 \times 10^7$ PFU/well; Figure S1 C and D). These findings show that phage activity differed not only in blood but also across bacterial growth states: LEJ106 was active against both planktonic bacteria in blood and mature biofilm, whereas LEJ99 showed high-dose blood activity but no significant effect on mature biofilm under the tested conditions.

**Supplementary Figure S1**

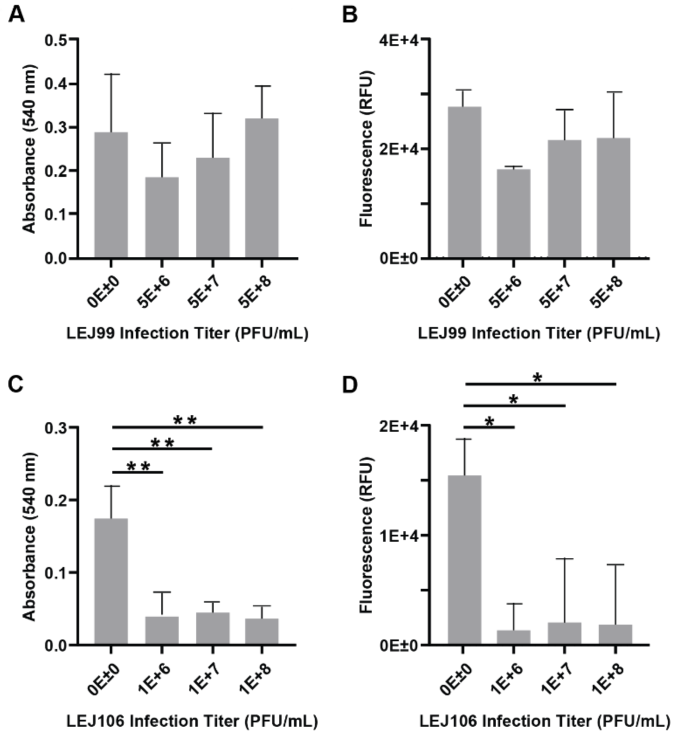


**Supplementary Figure S1. Activity of phages LEJ99 and LEJ106 against mature biofilms of *K. pneumoniae*.** Phage lysate with different concentrations was added to 24 hours-old biofilms of *K. pneumoniae* 17349 (A and B) and 42KC-108224-1 (C and D) in 96-well plates and incubated for 24 h. After incubation, the biofilm biomass was quantified using the crystal violet assay (A and C) and the metabolic activity was determined using the resazurin assay (B and D). Bars represent mean values and error bars indicate SD. Statistical significance was determined using the Ordinary one-way ANOVA (n=3), * $p < 0.05$, ** $p < 0.01$.

### Efficient phage-mediated bacterial control is not associated with increased inflammatory markers in infected porcine blood

#### Materials and Methods:

##### Determination of TNF-α and IL-1β concentrations in Kp infected and uninfected porcine blood.

The bactericidal assay was performed as described in the materials and methods section, with minor modifications. Blood was inoculated with *K. pneumoniae* strain 42KC-108224-1 at $6.7 \times 10^7$ CFU/mL. At $t_{60min}$, PBS, cefquinome (20 µg/mL) or phage LEJ106 (MOI 0.5 and 0.0005) was added to 250 µL blood aliquots and incubated for further 120 min or 420 min at 37°C. At time points $t_0$, $t_{60min}$, $t_{180min}$ and $t_{420min}$, plasma was collected by centrifugation of the blood samples at 2,000 x g for 15 min at 4 °C, and stored at -80 °C. Uninfected porcine blood, incubated with PBS or phage LEJ106 (concentration as for MOI 0.5) was included as a control. The concentration of TNF-α and IL-1β in the plasma samples of the bactericidal assay was determined using a TNF-α ELISA kit (DY690B, R&D Systems) and an IL-1β ELISA kit (DY681, R&D Systems) as recommended by the manufacturer with minor modifications. Volumes of capture antibody, samples, detection antibody and streptavidin-HRP were reduced by 50% while maintaining the original reagent ratios due to small sample volumes. The optical density was measured at 450 nm and 620 nm as a background reference by the BioTek Synergy H1 microplate reader. Statistical analysis was done using Friedman test.

#### Results:

Because phage particles are introduced directly into the bloodstream during therapeutic administration, we additionally explored whether exposure LEJ106 was associated with an acute inflammatory response in porcine blood. TNF-α and IL-1β were selected as representative early pro-inflammatory cytokines that can reflect activation of innate immune cells following exposure to foreign biological material. TNF-α concentrations increased over the 2- and 6-hours incubation period in infected blood (Supplementary Figure S2). However, TNF-α levels in LEJ106-treated samples were not significantly different from those in untreated infected blood or in cefquinome-treated controls. Significant differences were observed between the uninfected samples treated with PBS and the cefquinome or LEJ106-treated, infected samples at $t_{420min}$. IL-1β concentrations showed a similar pattern, with no significant differences between LEJ106-treated and PBS-treated infected samples (Supplementary Figure S2). Like for TNF-α, there was a significant difference between PBS-treated, but uninfected and cefquinome and LEJ106-treated, but infected samples at $t_{420min}$. Nevertheless, there was an increase in IL-1β concentration of the uninfected, LEJ106 treated samples compared to the PBS-treated samples. Samples that were below the limit of detection were treated as zero in the data analysis. These findings suggest that, under the conditions tested, exposure to the phage preparations was not associated with significant induction of these two inflammatory markers in hvKp-infected porcine blood.

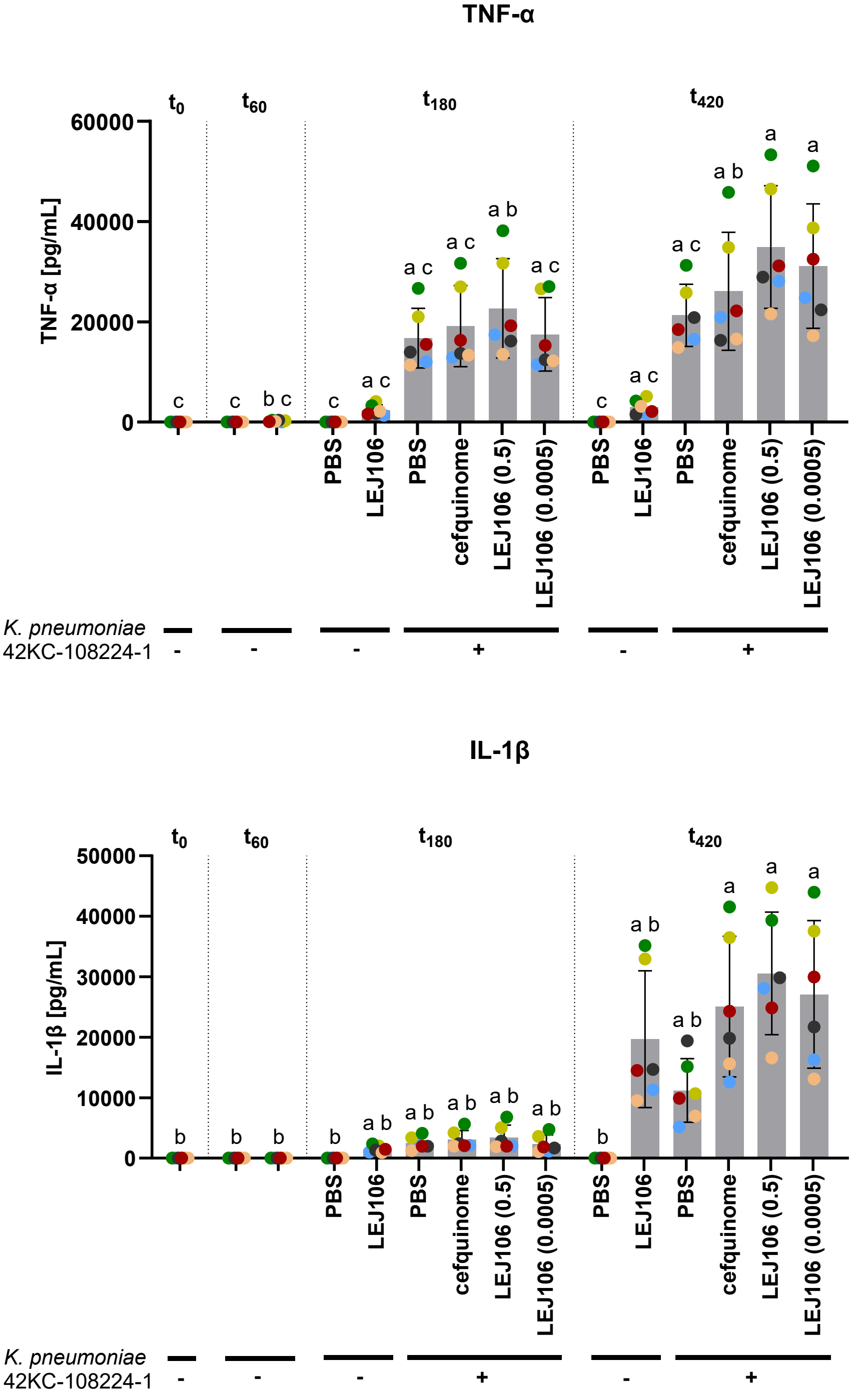


**Supplementary Figure S2.** Concentrations of the cytokines TNF-α and IL-1β in plasma samples obtained after the bactericidal assay with *K. pneumoniae* 42KC-108224-1 and phage LEJ106 with different concentrations were determined using corresponding ELISA kits. Uninfected samples treated with PBS or LEJ106 were included as a control. Bars represent mean values, colored points represent individual biological replicates and error bars indicate SD. Samples that were below the limit of detection were treated as zero in the data analysis. Statistical analysis was determined using the Friedman test. Different letters indicate statistically significant differences between groups. Groups sharing the same letter do not differ significantly.

#### Supplementary Table

Collection of tested *Klebsiella pneumoniae* strains with their corresponding sequence type, K- and O-type, number of antibiotic resistance classes and presence of *rmp* operon. LV refers to locus variation in MLST. For K-typing, ‘capsule null’ indicated strain decapsulation, ‘unknown’ indicates absence of a defined serotype for the existing locus, and ‘untypeable’ indicates low prediction confidence. Host strains of phages LEJ99 and LEJ106, 17349 and 42KC-108224-1, have been indicated in bold. Additional strains (excluding host strain) infected by LEJ106 are highlighted in yellow.

| Strain | Sequence Type | K-type | O-type | Antibiotic resistance classes | *rmpADC* |
|---|---|---|---|---|---|
| Kp01 | ST76 | K21 | O3/O3a | 1 | - |
| Kp02 | ST641 | capsule null | O5 | 0 | - |
| Kp03 | ST45-2LV | untypeable | O12 | 1 | - |
| Kp04 | ST307 | unknown | O2afg | 9 | - |
| Kp05 | ST307 | unknown | O2afg | 10 | - |
| Kp06 | ST1198 | K24 | O2a | 1 | - |
| Kp07 | ST45 | K62 | O2a | 6 | - |
| Kp10 | ST45 | K62 | O2a | 3 | - |
| Kp11 | ST15 | unknown | O1ab | 8 | - |
| Kp12 | ST15 | unknown | O1ab | 6 | - |
| Kp13 | ST15 | unknown | O1ab | 6 | - |
| Kp14 | ST1537 | K64 | O2a | 0 | - |
| Kp15 | ST15 | unknown | O1ab | 5 | - |
| Kp16 | ST23 | K1 | O1ab | 0 | *rmp 1* |
| Kp17 | ST6818 | K60 | O5 | 0 | - |
| Kp18 | ST65 | K2 | O1ab | 0 | *rmp 1* |
| Kp19 | ST23 | K1 | O1ab | 0 | *rmp 1* |
| Kp20 | ST3870-1LV | K57 | O3/O3a | 0 | - |
| Kp21 | ST307 | unknown | O2afg | 8 | - |
| Kp22 | ST35 | K2 | O1ab | 7 | - |
| Kp23 | ST307 | unknown | O2afg | 7 | - |
| Kp24 | ST258 | unknown | O2afg | 8 | - |
| **17349** | **ST4741** | **K63** | **O1ab** | **0** | **-** |
| Kp26 | ST5 | K39 | O1ab | 0 | - |
| Kp27 | ST2159 | K1 | O1ab | 0 | - |
| Kp28 | ST967 | K19 | O1ab | 8 | - |

| | | | | | |
|---|---|---|---|---|---|
| Kp29 | ST15 | K48 | O1ab | 9 | - |
| Kp30 | ST1966 | unknown | O5 | 0 | - |
| Kp31 | ST86 | K2 | O1ab | 0 | *rmp 1* |
| **42KC-108224-1** | **ST65** | **K2** | **O1ab** | **0** | ***rmp 1*** |
| Kp33 | ST4936 | K2 | O1ab | 0 | *rmp 1* |
| Kp34 | ST23-2LV | K57 | O2afg | 6 | - |
| Kp35 | ST395 | K39 | O1ab | 10 | *rmp 1* |
| Kp36 | ST395 | K39 | O1ab | 10 | *rmp 1* |
| Kp37 | ST395 | K39 | O1ab | 10 | *rmp 1* |
| Kp38 | ST5618-1LV | K31 | O3/O3a | 0 | - |
| Kp167 | ST133 | unknown | O1ab | 2 | - |
| Kp661 | ST792 | K25 | O3/O3a | 2 | - |
| Kp750 | ST792 | K25 | O3/O3a | 3 | - |
| Kp834 | ST15 | K24 | O1ab | 4 | - |
| KpFS | ST11 | K64 | O2a | 9 | *rmp 1* |
| KpGZ1 | ST11 | K64 | O2a | 9 | *rmp 1* |
| KpK3 | ST3 | K3 | O1ab | 0 | *rmp 2A* |
| KpK6 | ST489 | K53 | O3/O3a | 4 | - |
| KpXH1508 | ST11 | K64 | O2a | 9 | *rmp 1* |
